# Deep learning-based *de novo* peptide sequencing enables discrimination of isoleucine and leucine from conventional tandem mass spectra

**DOI:** 10.64898/2026.12.26.776900

**Authors:** Wout Bittremieux, Gwenneth Straub, Justin Sanders, Bruno Joel Hatungimana, Rachel Lundeen, Lisa Cavacini, David J. Vance, Nicholas J. Mantis, Miklos Guttman, William Stafford Noble

## Abstract

Leucine and isoleucine have identical masses and are widely considered indistinguishable by conventional tandem mass spectrometry, presenting a longstanding challenge for *de novo* peptide sequencing. Here we show that deep learning can resolve this ambiguity directly from standard higher-energy collisional dissociation spectra. We adapted the transformer-based sequencing model Casanovo to predict leucine and isoleucine separately, achieving an area under the receiver operating characteristic curve of 0.823 on a sequence-similarity-controlled test set, compared with 0.552 for a sequence-only classifier. During unrestricted *de novo* sequencing, leucine/isoleucine-specific amino acid average precision increased from 0.671 to 0.830. Spectral perturbation experiments and systematic fragment-ion analyses implicate subtle differences in local backbone fragmentation intensities as a source of discriminatory information. Applied to four independently characterized monoclonal antibodies, the model correctly assigned 88% of covered leucine and isoleucine positions in their variable regions. Our findings demonstrate that deep learning can recover previously inaccessible sequence information from routinely acquired mass spectra, without specialized fragmentation methods or additional experimental complexity.

## Introduction

Liquid chromatography–tandem mass spectrometry (LC-MS/MS) is the principal technology for large-scale proteomic analysis, enabling the identification and sequence characterization of proteins in complex biological samples. ^1^ In conventional bottom-up proteomics, proteins are enzymatically digested into peptides, which are separated by liquid chromatography and fragmented to generate tandem mass spectra. Beam-type collision-induced dissociation, commonly implemented as higher-energy collisional dissociation (HCD), predominantly produces b- and y-type fragment ions whose masses provide information about the peptide backbone sequence. ^2^ Peptide identification typically relies on database searching, in which experimental spectra are matched against sequences derived from a reference proteome. In contrast, *de novo* sequencing infers peptide sequences directly from their fragmentation spectra without requiring a sequence database. This capability is particularly important when the underlying protein sequence is unknown or incompletely represented in available databases, as in the characterization of antibodies with highly variable sequences, the identification of tumor-specific neoantigens, and the analysis of other sequence-divergent proteins. Despite advances in instrumentation and computational analysis, complete sequence determination remains challenging, in part because certain amino acid substitutions cannot be resolved from conventional fragment masses alone.

A prominent example is the distinction between leucine (Leu, L) and isoleucine (Ile, I), two constitutional isomers with identical elemental compositions and monoisotopic masses. Substitution of one residue for the other leaves the precursor mass unchanged and produces no mass difference in conventional b- and y-type fragment ions containing the substituted residue. Consequently, even high-resolution, accurate-mass measurements cannot distinguish these amino acids on the basis of their backbone fragment masses. In database-search workflows, Ile/Leu identities are generally inferred from the matched reference sequence rather than established directly from the experimental spectrum. Conventional *de novo* sequencing algorithms instead typically treat Ile and Leu as indistinguishable, reporting a common residue identity or assigning both to the same amino acid. This ambiguity is particularly consequential when no reliable reference sequence is available, as incorrect Ile/Leu assignments can prevent the recovery of an exact protein sequence.

However, the equivalence of Ile- and Leu-containing peptides in terms of precursor and backbone fragment masses does not necessarily imply that their complete fragmentation spectra are identical. Several experimental strategies have been developed to resolve Ile/Leu ambiguity by obtaining structural information beyond conventional backbone fragment masses. ^3^ Complementary enzymatic digestion can provide supporting evidence through differences in protease specificity, including the preferential cleavage of chymotrypsin after Leu compared with Ile. ^4^ However, such approaches depend on local sequence context and peptide coverage, and cleavage preferences do not necessarily provide unambiguous residue assignments. Alternatively, the distinct side-chain structures of Ile and Leu can be exploited through diagnostic fragmentation products. ^5;6^ High-energy activation and electron-based dissociation methods, including electron-transfer dissociation (ETD), ETD combined with supplemental collisional activation (EThcD), and charge-transfer dissociation, can generate side-chain cleavage products such as d- and w-type ions that distinguish the two residues by their characteristic masses. ^7;8^ Multistage mass spectrometry (MS^3^ or MS^n^) provides another route to discrimination through sequential isolation and fragmentation of selected backbone fragments or Ile/Leu-derived iminium ions. ^9;10^ These approaches have been applied successfully to peptide characterization and *de novo* antibody sequencing, demonstrating that Ile/Leu identity can be established experimentally. ^11;12^ Nevertheless, they generally require complementary digestion strategies, additional fragmentation stages, specialized dissociation methods, or targeted acquisition procedures, increasing analytical complexity and potentially limiting throughput.

Although conventional HCD spectra do not contain mass differences that directly distinguish Ile from Leu in their backbone fragments, fragment-ion intensities may encode additional structural information. The relative abundances of peptide fragments depend on several interacting factors, including amino acid sequence, protonation, precursor charge state, collision energy, and the relative propensities of individual backbone bonds to undergo cleavage. Ile and Leu differ in their side-chain branching, which occurs at the *β*-carbon in Ile and the *γ*-carbon in Leu. These structural differences could subtly alter local fragmentation pathways and the relative intensities of backbone fragments, even when the resulting fragment masses are identical. Such effects may be difficult to recognize through manual spectral interpretation or simple diagnostic-ion rules, particularly when differences between residue types are small relative to the variability introduced by peptide sequence and experimental conditions. Deep learning offers an alternative approach by identifying complex, context-dependent relationships between spectral features and amino acid identity from large collections of annotated spectra. This raises the possibility that conventional HCD spectra contain reproducible Ile/Leu-specific fragmentation signatures that can be learned computationally.

Here, we demonstrate that a transformer-based *de novo* peptide sequencing model can distinguish Ile from Leu using conventional HCD tandem mass spectra. We adapted Casanovo ^13;14^ to predict Ile and Leu as distinct amino acids and show that the model discriminates between the two residues with substantially greater accuracy than can be explained by sequence context alone. Computational perturbation experiments and systematic fragment-ion intensity analyses further indicate that subtle differences in the relative intensities of backbone fragments adjacent to Ile and Leu contribute to this discrimination. We additionally demonstrate the applicability of this approach to four independently characterized monoclonal antibodies, achieving high Ile/Leu assignment accuracy among covered positions in their heavy- and light-chain variable regions. Importantly, these predictions are obtained from standard HCD acquisitions without additional fragmentation stages or modifications to the experimental acquisition strategy. These results expand the sequence information accessible from conventional tandem mass spectra and provide a means of reducing Ile/Leu ambiguity in *de novo* peptide and antibody sequencing.

## Results

### Deep learning distinguishes Ile and Leu in conventional HCD spectra

Ile and Leu have identical elemental compositions and masses, such that substituting one residue for the other does not change the precursor mass or the masses of conventional b- and y-type fragment ions (Figure 1a). Consequently, their identities cannot be resolved from backbone fragment masses alone. To investigate whether additional spectral information could support their discrimination, we adapted Casanovo, ^13;14^ a transformer-based *de novo* peptide sequencing model, to predict Ile and Leu as distinct amino acids. Whereas the conventional Casanovo model replaces Ile with Leu during training and therefore cannot distinguish the two residues, the modified model, hereafter termed Casanovo_I/L_, learns to make separate predictions for each residue directly from MS/MS spectra.

**Figure 1:**
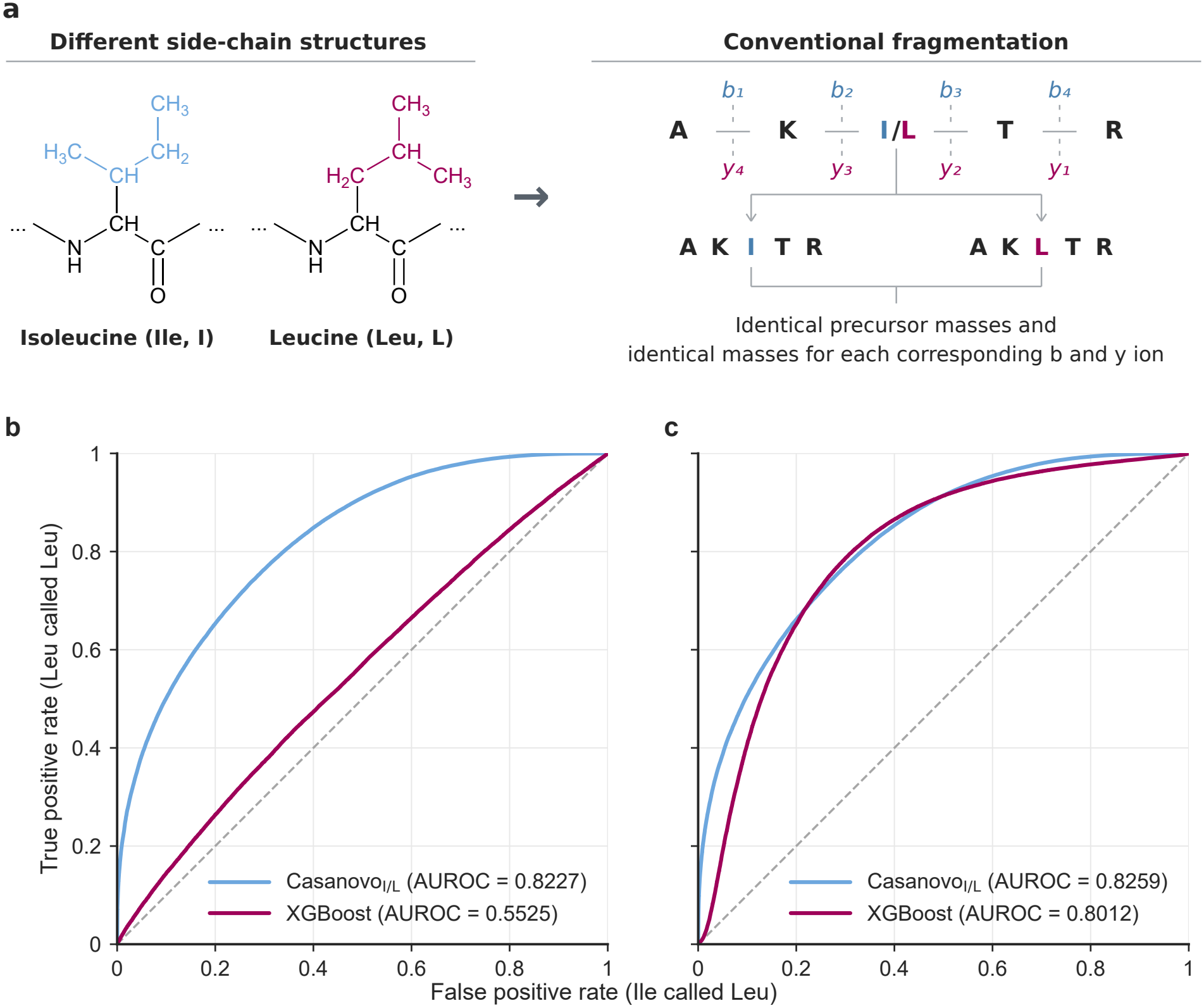
Deep learning enables discrimination of Ile and Leu from conventional HCD spectra. (a) Schematic illustrating the different side-chain structures of Ile and Leu and the identical precursor and conventional b/y fragment masses resulting from their substitution. (b) Receiver operating characteristic (ROC) curves for teacher-forced Ile/Leu classification using Casanovo_I/L_ and a sequence-only XGBoost classifier under sequence-similarity-aware partitioning. (c) ROC curves for the same classification task under conventional peptide-level partitioning.

We trained Casanovo_I/L_ using high-confidence peptide–spectrum matches (PSMs) from the MassIVE-KB collection, ^15^ comprising human proteomics data acquired using HCD on Orbitrap mass spectrometers. Although separating training and test data by peptide sequence is standard practice in *de novo* sequencing, this approach does not exclude shared sequence motifs between partitions, which may allow models to exploit conserved sequence patterns rather than information in the experimental spectra. To minimize this confounding effect, we developed a sequence-similarity-aware partitioning strategy in which (1) all Ile and Leu residues were replaced by a common placeholder, and (2) peptides sharing any seven-residue sequence segment (7-mer) after masking were grouped into connected components and assigned to the same training, validation, or test partition. This procedure yielded 1,424,947 training peptides, 178,370 validation peptides, and 178,346 test peptides (counted as distinct Ile/Leu-masked sequences) with no shared masked 7-mers between partitions.

We first evaluated the ability of Casanovo_I/L_ to distinguish Ile from Leu independently of its ability to reconstruct complete peptide sequences. For this purpose, we used teacher forcing, in which the model receives the correct preceding amino acids in its C-terminal-to-N-terminal decoding direction. To avoid effects related to enzymatic digestion, peptides containing Ile or Leu at the first or either of the final two sequence positions were excluded from this analysis. At each known Ile/Leu position, we extracted the prediction scores assigned to the two residues and used their difference to quantify the model’s preference for Leu over Ile. Because this evaluation provides the correct preceding sequence, however, discrimination could potentially arise from learned sequence patterns rather than the experimental spectrum. To assess this possibility, we trained a sequence-only XGBoost classifier that predicts the identity of a masked Ile/Leu residue from its surrounding peptide sequence without access to spectral information.

Under the sequence-similarity-aware partitioning strategy, Casanovo_I/L_ achieved an area under the receiver operating characteristic curve (AUROC) of 0.823 in the teacher-forced classification experiment, substantially exceeding the AUROC of 0.552 obtained with the sequence-only classifier (Figure 1b). The near-random performance of the sequence-only model indicates that sequence context alone provides little discriminatory information under this stringent evaluation. In contrast, the substantially higher performance of Casanovo_I/L_ supports the presence of informative Ile/Leu-dependent features in conventional HCD spectra.

To further assess the influence of sequence similarity, we repeated the classification experiments using conventional peptide-level partitions, which exclude identical peptide sequences across data splits but permit shared subsequences. Under this less stringent partitioning strategy, the AUROC of the sequence-only classifier increased markedly to 0.801, whereas Casanovo_I/L_ achieved a similar AUROC of 0.826 (Figure 1c). The pronounced improvement in sequence-only classification, which brings it close to Casanovo_I/L_, illustrates how shared sequence patterns can inflate apparent discrimination performance and why peptide-level partitioning alone is insufficient to evaluate Ile/Leu discrimination. By contrast, the relative stability of Casanovo_I/L_ across the two partitioning strategies provides further evidence that its predictions are not primarily driven by memorized sequence context. Together, these results demonstrate that conventional HCD spectra contain information that enables a deep learning model to distinguish Ile from Leu, despite the absence of diagnostic differences in precursor and backbone fragment masses.

### Ile/Leu-aware training improves *de novo* peptide sequencing

Although the teacher-forced experiments demonstrate that Casanovo_I/L_ can distinguish Ile from Leu when the preceding sequence is known, practical *de novo* sequencing requires the model to reconstruct complete peptide sequences without this information. We therefore evaluated Casanovo_I/L_ under unrestricted *de novo* inference, in which the model generates each amino acid prediction based on the experimental spectrum and its own preceding predictions. We compared its performance with that of a conventional Casanovo model trained to treat Ile and Leu as equivalent. Both models were evaluated under two conditions: one in which Ile and Leu were considered interchangeable, and another in which their identities were required to match the reference sequence. Performance was quantified using precision–coverage curves, with predictions ranked by model confidence and average precision calculated across coverage levels.

When Ile and Leu were treated as equivalent, both models achieved comparable peptide-level average precision, with values of 0.892 for the conventional model and 0.874 for Casanovo_I/L_ (Figure 2a). However, when correct Ile/Leu assignments were required, the average precision of the conventional model decreased to 0.558, whereas Casanovo_I/L_ retained an average precision of 0.730. Thus, explicitly modeling Ile and Leu increased peptide-level average precision by 0.172 under the stricter evaluation, with only a minimal reduction in performance when the two residues were considered interchangeable.

**Figure 2:**
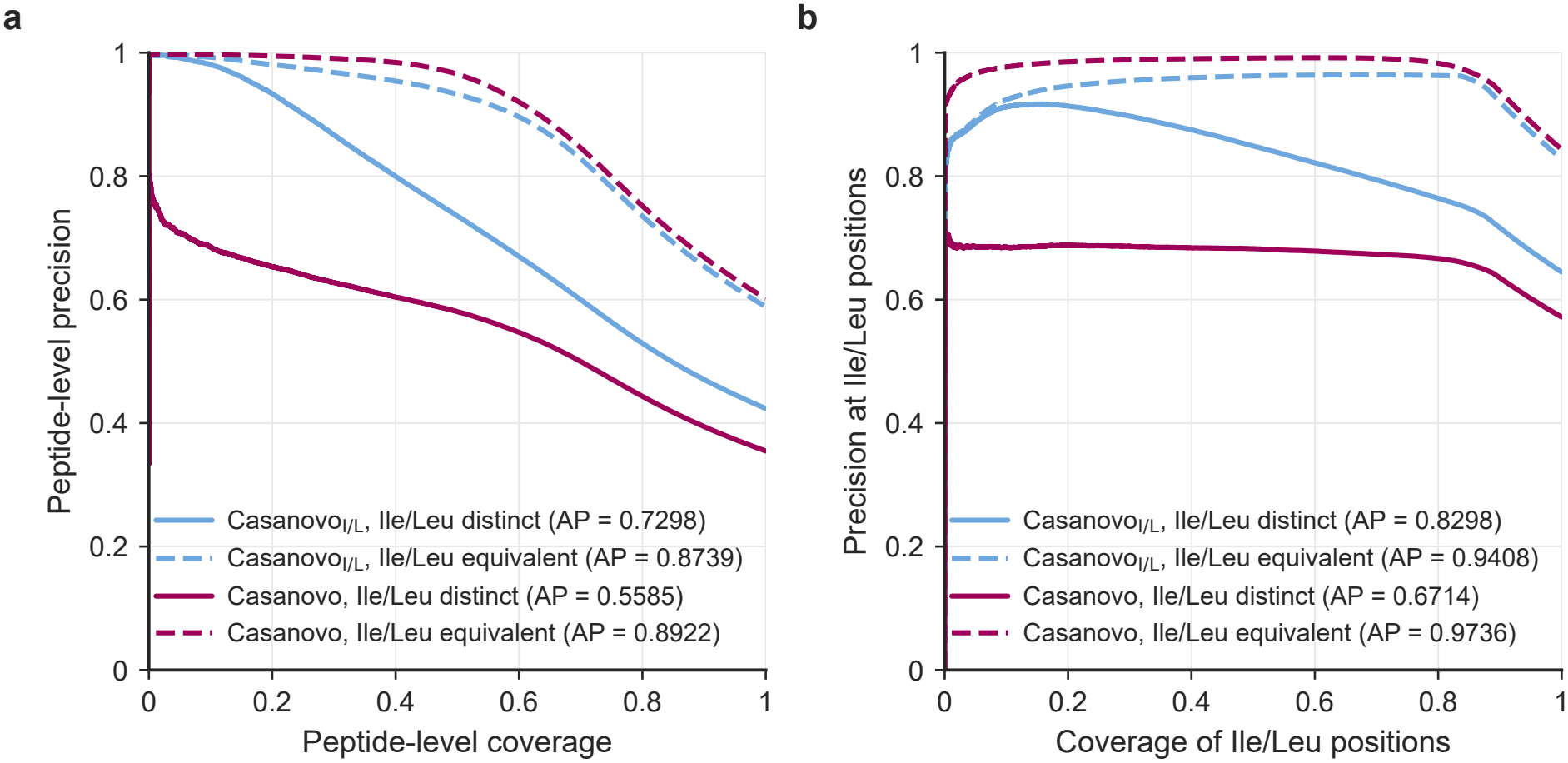
Ile/Leu-aware training improves *de novo* peptide sequencing performance. (a) Peptide-level precision–coverage curves for conventional Casanovo and Casanovo_I/L_ during unrestricted *de novo* sequencing. (b) Corresponding precision–coverage curves restricted to Ile/Leu positions. Both models are evaluated with Ile and Leu treated either as equivalent or as distinct residues. Average precision (AP) is reported for each curve. Predictions are ordered by model confidence, and performance is evaluated on the sequence-similarity-aware held-out test set.

The improvement was particularly pronounced when evaluating Ile and Leu positions directly. Under the strict evaluation, Ile/Leu-specific amino acid average precision increased from 0.671 for the conventional model to 0.830 for Casanovo_I/L_ (Figure 2b). At 5% coverage, Casanovo_I/L_ achieved 88.7% precision for Ile/Leu assignments, an improvement of 20.2 percentage points over the conventional model. At the level of all amino acids, average precision increased from 0.929 to 0.954 when Ile and Leu were evaluated separately, whereas both models achieved nearly identical performance when these residues were considered equivalent (0.964 and 0.960, respectively; Supplementary Figure 1).

These results establish that the discrimination observed in teacher-forced classification translates into improved sequence accuracy during unrestricted *de novo* sequencing. Importantly, the ability to distinguish Ile from Leu is gained without substantially compromising overall sequencing performance.

### Differences in backbone fragment intensities provide a signature of Ile/Leu identity

We next investigated which spectral features contribute to Casanovo_I/L_’s ability to distinguish between Ile and Leu. One possibility is that the model detects low-abundance diagnostic fragments that directly distinguish the two residues. Side-chain cleavage products, including d- and w-type ions, can differentiate Ile from Leu under suitable dissociation conditions but are not generally expected to occur at appreciable abundances in conventional HCD spectra. Nevertheless, if such fragments were present, even at low intensities, they could provide the model with a direct means of identifying the two residues. To investigate this possibility, we systematically evaluated individual peak intensities at *m/z* offsets spanning −100 to +100 relative to the b- and y-type fragment ions containing Ile or Leu, using a bin width of 0.1 *m/z*. Across 4,000 evaluated offsets, the maximum absolute deviation in classification AUROC from the random expectation of 0.5 was only 0.011128. We similarly examined 1,500 *m/z* bins between 50 and 200 *m/z* to assess whether low-mass fragments, including potential iminium-related products, contained discriminatory information.

Again, no individual feature showed appreciable discrimination, with a maximum absolute AUROC deviation of 0.01903. These results provide no evidence that individual diagnostic side-chain or low-mass fragments account for the model’s ability to distinguish Ile from Leu under the acquisition conditions examined.

An alternative explanation is that the different side-chain structures of Ile and Leu subtly influence the relative intensities of conventional backbone fragments. Unlike diagnostic ions, such intensity differences would be difficult to identify directly because fragmentation patterns also depend strongly on peptide sequence, charge state, and other experimental factors. To investigate whether Casanovo_I/L_ exploits such patterns, we developed a computational perturbation approach that modifies subsets of peak intensities to identify changes sufficient to reverse the model’s Ile/Leu prediction while preserving the remainder of the peptide and spectrum. Starting from correctly sequenced spectra containing a single Ile or Leu residue, we iteratively introduced small, random intensity perturbations until the model assigned the alternative residue. We then removed unnecessary modifications to identify a reduced set of peaks associated with the prediction change. Applying this approach to spectra of 200 peptides randomly selected from the held-out test dataset reversed the Ile/Leu prediction in 153 spectra (76.5%), with a median of four changed peaks after pruning. The changed peaks that matched annotated fragments were concentrated at the backbone cleavage immediately C-terminal to the Ile/Leu residue, that is, the b-type ion ending with the residue and the y-type ion beginning just after it, where 13% of annotated b-series and 21% of annotated y-series peaks were changed (Figure 3a,b). In contrast, fragments arising from more distant backbone cleavages were changed less often (about 2–12% of annotated peaks). Overall, although most changed peaks (64%) did not match an annotated fragment, an even larger proportion (74%) of the unchanged peaks in the same spectra were also unannotated, so annotated fragments were modestly enriched among the changed peaks. Furthermore, in the 42 spectra in which a single changed peak was sufficient to reverse the prediction, that peak was an annotated fragment in 38 cases, most often the y-type ion at the bond immediately C-terminal to the Ile/Leu residue. Closer inspection of inversions associated with unannotated peaks revealed that in nearly all cases the fragment ion was either a second isotope of a b/y ion adjacent to Ile/Leu, or an internal ion associated with secondary cleavage of a b/y ion formed adjacent to Ile/Leu positions. These findings suggest that the model exploits local differences in conventional backbone fragment intensities to distinguish the two residues.

**Figure 3:**
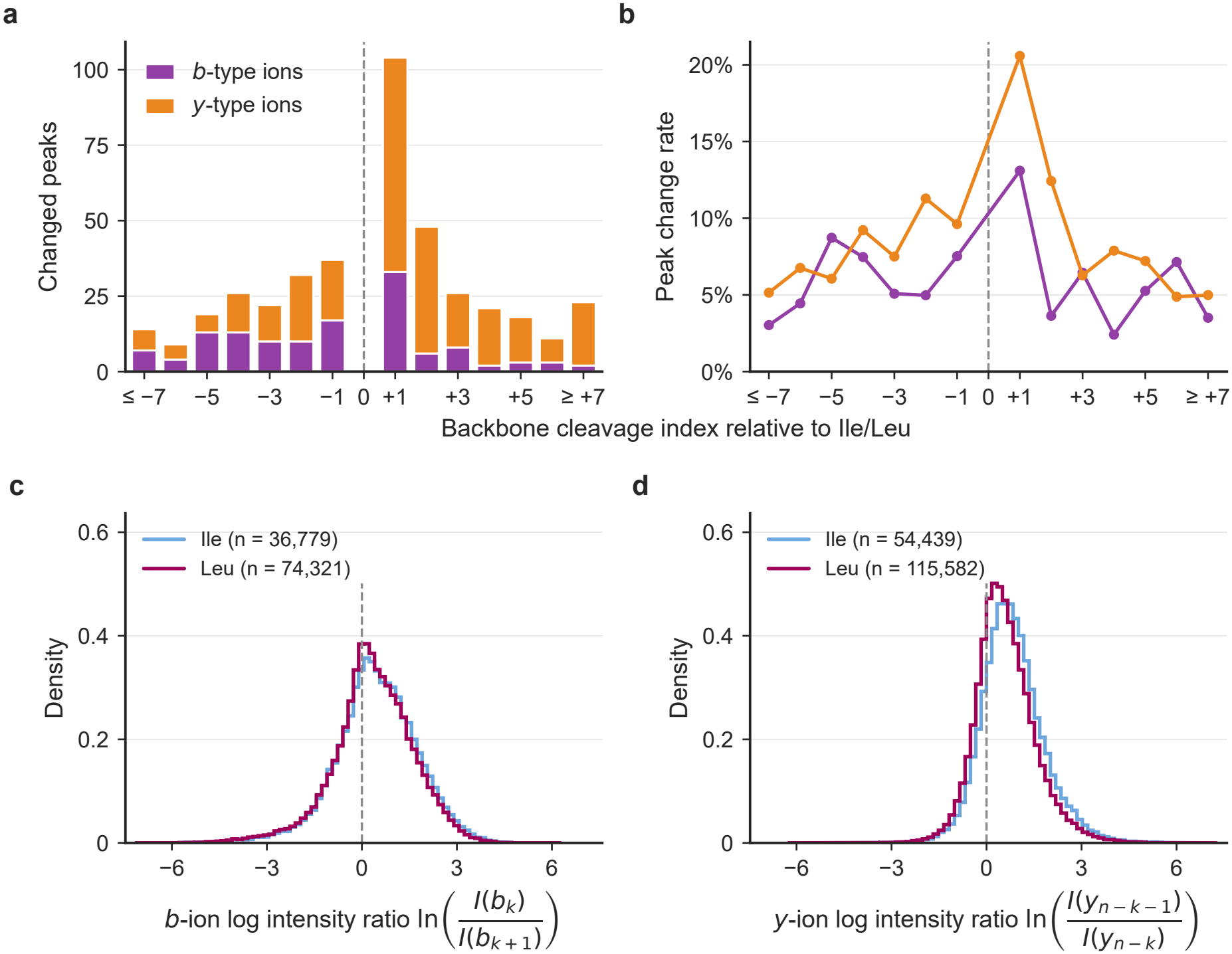
Local backbone fragment intensities contain information about Ile/Leu identity. (a) Spectral perturbation experiments on 200 selected peptides identified peak-intensity changes that reversed the predicted Ile/Leu identity in 153 spectra while preserving the remainder of the predicted peptide sequence. The changed peaks are grouped by ion series and backbone cleavage index relative to Ile/Leu. Indices −1 and +1 denote the cleavages immediately N- and C-terminal to Ile/Leu, respectively. Peaks matching no annotated fragment (742 of 1,152) are omitted. (b) Fraction of annotated peaks that changed at each cleavage index in the 153 spectra. (c,d) Distributions of log intensity ratios for adjacent b-type (c) and y-type (d) fragment ions in spectra containing Ile or Leu. For a peptide of length *n* with Ile or Leu at position *k* (zero-indexed from the N-terminus), each ratio divides the intensity of the fragment without Ile/Leu (*b*_*k*_ or *y*_*n−k−*1_) by that of the fragment containing it (*b*_*k*+1_ or *y*_*n−k*_).

To determine whether these model-sensitive features reflected systematic differences in experimental fragmentation behavior, we compared the relative intensities of b- and y-type ions flanking Ile and Leu positions across the full held-out dataset. Specifically, we calculated the logarithmic intensity ratios of b- and y-type fragment ions generated by cleavage immediately before and after each Ile/Leu residue, considering only spectra in which both fragments were observed. Analysis of the test data comprising 278,346 spectra revealed systematic shifts in the distributions of both b- and y-ion intensity ratios between Ile- and Leu-containing peptides (Figure 3c,d). These differences were consistent with a greater relative abundance, for Leu than for Ile, of the b- and y-type fragments that contain the residue (*b*_*k*+1_ and *y*_*n−k*_) compared with the adjacent fragments that end just before it (*b*_*k*_ and *y*_*n−k−*1_). Although the distributions overlapped substantially, indicating that individual intensity ratios do not provide unambiguous residue assignments, the observed shifts demonstrate that conventional backbone fragmentation contains subtle patterns associated with Ile/Leu identity. The ability of Casanovo_I/L_ to integrate these intensity differences across multiple fragments and sequence contexts may explain how it achieves substantially greater discrimination than is possible from individual spectral features.

Together, these analyses support an important role for local backbone fragment intensity patterns in the discrimination of Ile and Leu from conventional HCD spectra. Although the different side-chain branching patterns of the two residues provide a plausible structural basis for the observed differences in fragmentation behavior, the underlying mechanism remains to be established. Importantly, the perturbation experiments identify spectral features that influence model predictions rather than proving that these features constitute the only source of discriminatory information. Nevertheless, the combination of model perturbation and systematic intensity analysis provides evidence that subtle differences in conventional backbone fragmentation contribute to the ability of Casanovo_I/L_ to distinguish amino acids with identical masses.

### Conventional HCD-based *de novo* sequencing resolves Ile/Leu ambiguities in antibody variable regions

The ability to distinguish Ile from Leu *de novo* without specialized fragmentation methods is particularly relevant for monoclonal antibody sequencing, where the extensive diversity of antibody variable regions can limit reference-based sequence identification. Accurate residue assignments are especially important in these regions because amino acid substitutions may alter antibody identity and, depending on their location, antigen recognition. To evaluate the applicability of Casanovo_I/L_ to this setting, we analyzed four novel, recently characterized human IgG1 monoclonal antibodies, F946, BV5, F945, and KME2, originally isolated from individuals with Lyme disease. The antibodies were digested using complementary proteases, including LysN, LysC, LysC combined with trypsin, GluC, and alpha-lytic protease, to generate overlapping peptide coverage, followed by conventional HCD MS/MS analysis on an Orbitrap Eclipse mass spectrometer (Figure 4a).

**Figure 4:**
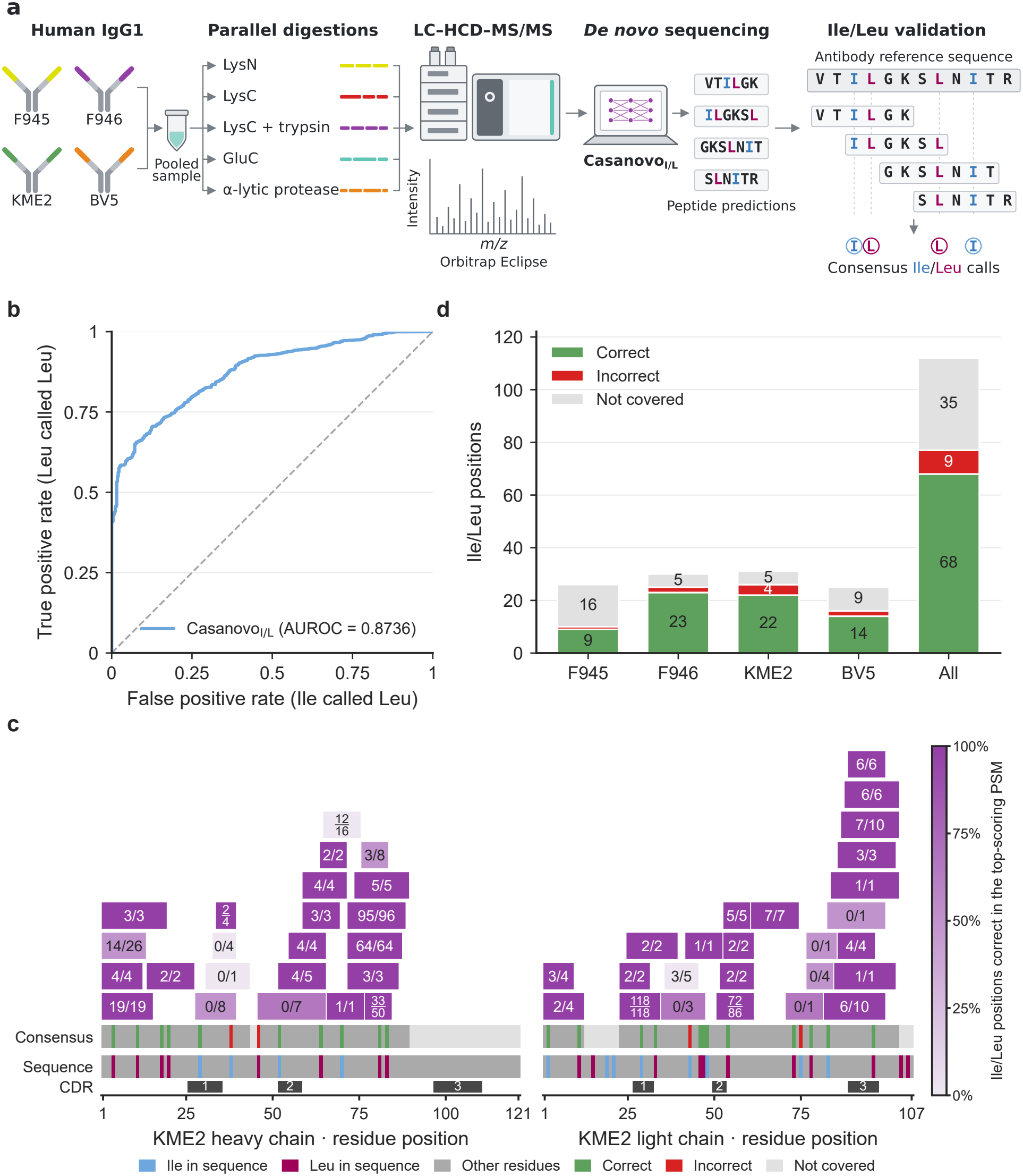
*De novo* sequencing resolves Ile/Leu ambiguities in antibody variable regions. (a) Overview of the antibody sequencing workflow. Four independently characterized human IgG1 monoclonal antibodies were subjected to complementary proteolytic digestions, conventional LC-HCD-MS/MS analysis, and Casanovo_I/L_ *de novo* sequencing. (b) ROC curve for teacher-forced Ile/Leu classification in antibody heavy- and light-chain variable regions. (c) Representative peptide predictions aligned to antibody variable regions, illustrating overlapping sequence coverage, Ile/Leu assignments, and the corresponding position-level consensus. The numbered CDR track marks complementarity-determining regions 1–3. Numbers on each peptide indicate the total number of correct PSMs and the total number of PSMs for that peptide. Each distinct peptide is colored according to the proportion of Ile/Leu positions that are predicted correctly by the top-scoring PSM associated with that peptide. (d) Summary of Ile/Leu assignments across the four antibodies after applying a minimum Casanovo confidence score of 0.5. Each stacked bar shows the numbers of correct, incorrect, and not covered Ile/Leu positions in the heavy- and light-chain variable regions of each antibody and of all four together.

We first examined whether the learned discrimination generalized to these independently acquired antibody spectra. Using teacher-forced residue classification, as described above, we evaluated the model’s ability to distinguish Ile from Leu at positions within the heavy- and light-chain variable regions. Casanovo_I/L_ achieved an AUROC of 0.874 (Figure 4b), comparable to its performance on the held-out proteomics dataset. This result indicates that the learned Ile/Leu discrimination extends to antibody-derived peptides acquired in an independent experimental setting.

We next evaluated Ile/Leu assignments during unrestricted *de novo* sequencing, in which complete peptide sequences were predicted directly from the experimental spectra without providing the correct amino acid sequence. Of the 77,179 PSMs generated across the antibody dataset, 17,329 passed a minimum Casanovo score threshold of 0.5. These predictions were aligned to the known antibody sequences, allowing Ile/Leu substitutions, and the highest-scoring prediction was selected for each peptide location, that is, each reference peptide at a given position in a given antibody chain. Among 105 peptide locations containing at least one Ile or Leu residue, 86 had correct Ile/Leu assignments, corresponding to a peptide-level accuracy of 81.9%.

Because the complementary digestions generated overlapping peptides, multiple predictions could contribute evidence for the same Ile/Leu position within the antibody variable regions (Figure 4c, Supplementary Figure 2). We therefore assigned a consensus residue at each Ile/Leu position from the most confident Ile/Leu score among all retained PSMs covering that position. Across the heavy- and light-chain variable regions of the four antibodies, 77 of 112 Ile/Leu positions were covered by high-confidence peptide predictions (68.8% coverage). Of these 77 positions, 68 were correctly assigned and nine were incorrectly assigned, yielding a position-level accuracy of 88.3% (Figure 4d). Without confidence filtering, 81 positions were correctly assigned, 12 were incorrectly assigned, and 19 were not covered. Thus, confidence filtering reduced incorrect assignments at the cost of leaving some additional positions unresolved, highlighting the trade-off between accuracy and coverage. Importantly, all of the consensus Ile/Leu predictions were correct for peptides specifically at or immediately adjacent to the hypervariable complementarity determining regions (CDRs).

## Discussion

Our findings challenge a longstanding assumption in mass spectrometry-based peptide sequencing: that Ile and Leu cannot be distinguished using conventional collision-based fragmentation. Although these residues are indistinguishable by precursor and backbone fragment masses, subtle differences in their fragmentation spectra contain additional information that can support probabilistic residue assignments. This distinction between the information encoded in an experimental measurement and the information accessible through conventional interpretation is central to the present work. By exploiting subtle spectral patterns rather than relying on diagnostic fragment masses, deep learning makes it possible to distinguish Ile from Leu without requiring reference sequences, which are available for database searching but absent for *de novo* sequencing, or specialized fragmentation methods, which often require expensive instrumentation or additional experimental complexity and are therefore less widely accessible. More broadly, this finding suggests that some longstanding limitations of tandem mass spectrometry may arise not from an absence of discriminatory information in the spectra, but from the inability of conventional interpretation methods to fully exploit all of the information they contain.

To better understand the spectral information underlying this discrimination, we performed post hoc analyses to identify fragmentation features associated with the model’s predictions. These analyses revealed systematic differences in the relative intensities of backbone fragments immediately adjacent to Ile and Leu residues, whereas individual diagnostic side-chain and low-mass ions showed no appreciable discriminatory signal. The fact that prediction inversions could also be induced by altering the intensities of the second isotopic peaks reveals that Casanovo is also using the intensities of the full isotopic series and not just the monoisotopic peaks. Unlike diagnostic ions that can be interpreted directly, these intensity differences are subtle, exhibit substantial overlap between the two residues, and depend on the broader fragmentation context. This explains why they have remained largely unrecognized by conventional spectrum interpretation approaches that primarily emphasize fragment masses and characteristic product ions. The distinct side-chain branching patterns of Ile and Leu provide a plausible structural basis for these observations, potentially influencing the relative propensities of neighboring backbone bonds to fragment. Under the mobile proton model, the bulkier *β*-branched side chain of isoleucine imposes greater local steric hindrance adjacent to the peptide backbone, very subtly altering the relative transition state energetics of cleavage at the N-terminal versus C-terminal flanking amide bond. ^16^ However, this does not definitively determine the precise fragmentation mechanisms responsible for the observed differences, and the features identified through computational perturbation are not necessarily causal or exhaustive explanations of the model’s predictions. Rather, the ability to integrate multiple weak, context-dependent spectral signals may be central to the model’s discrimination capability.

The practical significance of this approach lies in its compatibility with established proteomics workflows. It demonstrates that Ile/Leu-resolved predictions can be obtained directly from routinely acquired HCD spectra, without additional fragmentation stages, specialized acquisition methods, or increased experimental complexity. This is particularly valuable for *de novo* sequencing applications in which reference sequences are unavailable or incomplete. Antibody characterization provides an important example, as accurate determination of variable-region sequences is essential for establishing molecular identity, yet conventional mass spectrometry often leaves Ile/Leu positions unresolved. Similar opportunities may arise in immunopeptidomics and other applications involving sequence variation not adequately represented in reference databases.

Since subtle differences in peak intensities appear to be critical for accurate Ile/Leu prediction, there is an expected benefit from acquiring spectra with superior ion statistics for more precise relative intensities. Often LC-MS/MS data acquisition for proteomics is tuned to acquire minimal MS/MS spectral quality in order to maximize the number of spectra and thereby proteome coverage. However, for *de novo* Ile/Leu predictions, we posit that it may be beneficial to acquire higher MS/MS spectral quality at the expense of coverage to ensure higher confidence Ile/Leu predictions. Nevertheless, learned Ile/Leu assignments should complement rather than replace orthogonal sequencing evidence, particularly when unambiguous sequence determination is required.

Important challenges remain before this capability can be applied broadly. Individual residue assignments are not uniformly reliable, and incomplete peptide coverage continues to limit the fraction of positions that can be resolved. Accurate calibration of residue-level confidence estimates and more systematic integration of evidence across spectra could help distinguish reliable assignments from those requiring additional validation. Moreover, the present findings are based predominantly on Orbitrap HCD data, and the transferability of the learned fragmentation signatures across instruments, collision energies, peptide classes, and laboratories warrants further investigation. Controlled experiments using synthetic peptide pairs differing exclusively by Ile/Leu substitution would also provide an opportunity to isolate the contributions of side-chain structure, local sequence environment, and fragmentation conditions, thereby clarifying the underlying physical mechanisms.

Beyond improving Ile/Leu discrimination, this work illustrates a broader direction for computational mass spectrometry: extracting molecular information from subtle spectral patterns that are not readily accessible through conventional approaches for data interpretation. Rather than requiring increasingly specialized measurements to resolve every analytical ambiguity, advances in spectral interpretation may reveal information that is already present in routinely acquired data, expanding the capabilities of established mass spectrometry workflows.

## Methods

### Antibody samples and sample preparation

#### Antibody origin, expression, and purification

Four human IgG1 monoclonal antibodies (F946, BV5, F945, and KME2), originally cloned from B cells isolated from individuals with Lyme disease, were used for independent evaluation of Ile/Leu discrimination. The cDNA sequences encoding the heavy-chain and light-chain variable domains were determined as previously described. ^17^ The antibodies were recombinantly expressed in HEK293 cells and purified by Protein A affinity chromatography. ^18^ All four antibodies were pooled prior to MS/MS analysis. Their reference amino acid sequences were used to evaluate *de novo* sequencing predictions but were not provided to Casanovo during inference.

#### Protein denaturation, reduction, and alkylation

Purified antibodies in phosphate-buffered saline were denatured by adding urea and Tris buffer to final concentrations of 8 M and 100 mM (pH 8.0), respectively. Disulfide bonds were reduced with 10 mM dithiothreitol (DTT) at 50 °C for 30 min. Free cysteine residues were subsequently alkylated with 20 mM iodoacetamide for 1 h in the dark. Unreacted iodoacetamide was quenched by adding a further 10 mM DTT.

#### Proteolytic digestion and sample cleanup

Reduced and alkylated samples were diluted with 10 mM Tris (pH 8.0) containing 1 mM CaCl_2_ to reduce the urea concentration to 0.5 M. Separate digestions were performed using LysN, LysC, LysC combined with trypsin, GluC, or alpha-lytic protease, at an enzyme-to-substrate ratio of 1:50. Samples were incubated overnight at 37 °C, and digestion was quenched by adding formic acid to a final concentration of 0.5%. Peptides were desalted using C18 spin filters (Fisher Scientific) and concentrated to 20 *μ*l using a vacuum concentrator. For each LC-MS/MS analysis, 5 *μ*l of the resulting peptide solution was injected.

### Liquid chromatography and tandem mass spectrometry

#### Liquid chromatography

Peptides were separated using a Waters ACQUITY M-Class nanoLC system coupled to an Orbitrap Eclipse Tribrid mass spectrometer (Thermo Fisher Scientific). Samples were loaded onto a nanoEase M/Z Symmetry C18 trap column (100 Å pore size, 5 *μ*m particle size, 180 *μ*m× 20 mm; Waters) at 4 *μ*l min^−1^ in 100% solvent A for 4 min. Peptides were subsequently separated on a nanoEase M/Z Peptide CSH C18 analytical column (130 Å pore size, 1.7 *μ*m particle size, 75 *μ*m ×25 cm; Waters), maintained at 45 °C, with a flow rate of 300 nl min^−1^. Solvent A consisted of 0.1% formic acid in water, and solvent B consisted of 0.1% formic acid in acetonitrile. Peptides were eluted using a linear gradient from 2% to 40% solvent B over 120 min, followed by a wash at 95% solvent B and column re-equilibration, for a total run time of 145 min. A blank injection using the complete analytical method was performed between samples to minimize carryover.

#### Ionization and FAIMS

The analytical column was coupled to a PicoTip emitter mounted on a Nanospray Flex ion source (Thermo Fisher Scientific). Electrospray ionization was performed in positive-ion mode at a spray voltage of 2.0 kV and an ion transfer tube temperature of 300 °C. A FAIMS Pro Duo interface (Thermo Fisher Scientific) was operated at standard resolution with a total carrier gas flow of 4.2 l min^−1^. Compensation voltages of −40, −55, and −70 V were cycled with a 3-s acquisition cycle at each compensation voltage.

#### Mass spectrometry acquisition

At each FAIMS compensation voltage, full-scan mass spectra (MS1) were acquired in the Orbitrap at a resolution of 120,000 over an *m/z* range of 375–1,500, with a normalized automatic gain control target of 250% and a maximum injection time of 100 ms. Precursor ions with charge states of 2–8 and intensities exceeding 1 ×10^5^ were selected for fragmentation. Precursors were isolated in the quadrupole using an isolation width of 1.6 *m/z* and fragmented by HCD at a normalized collision energy of 30%. Tandem mass spectra (MS2) were acquired in the Orbitrap at a resolution of 30,000 over an *m/z* range of 100–3,500, with a maximum injection time of 200 ms. Dynamic exclusion was set to 10 s with a mass tolerance of ±10 ppm. For the combined LysC and trypsin digestion, the dynamic exclusion list was shared across the three FAIMS compensation voltages; for the remaining digestions, an independent exclusion list was maintained at each compensation voltage.

All Ile/Leu discrimination experiments used conventional single-stage HCD tandem mass spectra. No additional MS^3^ fragmentation, electron-based dissociation, or targeted acquisition of diagnostic Ile/Leu fragments was performed.

### Proteomics datasets and data partitioning

#### Source proteomics datasets

Models were trained and evaluated using PSMs from MassIVE-KB, ^15^ a collection of human proteomics data acquired on Thermo Orbitrap mass spectrometers using HCD. We used a previously curated collection of 30,504,897 tryptic PSMs from MassIVE-KB v1 ^19^ combined with 1,110,005 PSMs from the multi-enzyme portion of MassIVE-KB v2. In the combined data, we converted deamidations of N and Q to the isomeric amino acids (N[Deamid] →D and Q[Deamid] →E). We also eliminated spectra with fewer than 20 peaks, PSMs with charge states outside the range 2–4, as well as PSMs containing rare post-translational modifications (phosphorylation and N-terminal carbamylation + ammonia-loss). We then randomly downsampled the remaining data to contain one PSM per distinct precursor (i.e., peptide+charge combination), resulting in a dataset containing 2,793,417 spectra.

#### Peptide filtering and sequence-similarity-aware partitioning

To limit the influence of sequence similarity between training and evaluation data, we developed a partitioning procedure based on shared peptide subsequences. Unique peptide sequences were first extracted from the annotated spectra, disregarding post-translational modifications for the purpose of data partitioning. All Ile and Leu residues in the remaining sequences were replaced with a common placeholder X, such that peptides differing only by Ile/Leu substitutions were represented by identical masked sequences. We then constructed an undirected graph in which each node represented a peptide (an unmasked sequence, with deamidated residues already converted as described above) and an edge connected two peptides if their masked sequences shared at least one seven-residue subsequence (7-mer) or were identical. The choice of 7-mers was motivated by an initial evaluation using 6-mers, for which more than 90% of peptides belonged to a single connected component. Peptides of length 6 were connected only if their masked representations were identical. Connected components were identified, shuffled at random, and stably sorted in descending order of size. Each component was assigned in its entirety to the training, validation, or test partition, targeting an overall allocation ratio of 80:10:10 in terms of the number of peptides. Components were assigned sequentially to the partition with the smallest ratio of its current size to its target size. This procedure ensures that no two peptides in different partitions share a masked 7-mer, so in particular peptides that differ only by Ile/Leu substitutions are always assigned to the same partition. The final partition contained 1,424,947 training peptides (2,237,667 spectra), 178,370 validation peptides (277,404 spectra), and 178,346 test peptides (278,346 spectra), where each peptide is a distinct Ile/Leu-masked sequence.

#### Conventional peptide-level partitioning

We also split the full dataset using conventional peptide-level data partitions. As in the 7-mer partitioning, unique peptide sequences were first extracted from the annotated spectra, disregarding post-translational modifications and replacing Ile/Leu with X. The resulting peptides were then split randomly into training, validation, and test sets with proportions 80:10:10. The final partition contained 1,425,310 training peptides (2,234,123 spectra), 178,174 validation peptides (280,054 spectra), and 178,179 test peptides (279,240 spectra), where each peptide is a distinct Ile/Leu-masked sequence.

### Casanovo_I/L_ model and training

Casanovo is a transformer-based *de novo* peptide sequencing model that predicts amino acid sequences directly from MS/MS spectra. ^13;14^ The model represents observed fragment-ion peaks using their mass-to-charge ratios and intensities and generates peptide sequences autoregressively, conditioning each amino acid prediction on the encoded spectrum and previously predicted residues. Amino acids are generated in the C-terminal-to-N-terminal direction.

In this work, we trained two Casanovo models, with and without distinguishing Ile and Leu residues. Each model was trained using Casanovo version 5.2.2. The amino acid vocabulary included one fixed modification (cysteine carbamidomethylation) and four variable modifications (methionine oxidation, and N-terminal acetylation, carbamylation, and ammonia loss). The number of training epochs was set to 40, and `cosine_schedule_period_iters` was set so that the training halted at the first local minimum of the cosine learning rate schedule. The configuration parameter `replace_isoleucine_with_leucine` was set to `true` for Casanovo and `false` for Casanovo_I/L_. All other configuration parameters were set to their default values, including a batch size of 32 and learning rate of 5 × 10^−4^. The two models were trained using the training set from the similarity-aware partition. As an additional control, we also trained a second Casanovo_I/L_ model using the conventional peptide-based partitioning (Figure 1c). In each case, the checkpoint with the lowest validation loss was selected for subsequent evaluation. Each training run required approximately 54 h on a single NVIDIA L40 GPU with 48 GB of memory. The resulting Ile/Leu-aware model, trained from the sequence-similarity-aware partition, is publicly available as part of Casanovo version 5.3.0, in which Ile/Leu discrimination is enabled by default.

### Model evaluation and spectral analysis

#### Evaluation of *de novo* peptide predictions

The performance of conventional Casanovo and Casanovo_I/L_ was assessed using *de novo* sequencing of held-out MS/MS spectra. Spectra with fewer than 20 peaks, which Casanovo does not sequence, were excluded; the few remaining spectra for which Casanovo produced no prediction (74 for Casanovo_I/L_ and 79 for Casanovo) were retained, assigned a score of −1, and counted as incorrect. Predicted peptide sequences were compared with their reference annotations under two evaluation conditions: an Ile/Leu-equivalent condition, in which all Ile residues were treated as Leu in both predictions and reference sequences, and an Ile/Leu-distinct condition, in which the two amino acids were evaluated separately.

At the peptide level, a prediction was considered correct only when the complete predicted sequence exactly matched the reference sequence (with or without treating Ile/Leu as synonyms). Predictions were ranked in descending order of their Casanovo confidence scores. Coverage was defined as the fraction of all evaluated test spectra for which a prediction was retained at the corresponding confidence threshold. At each coverage level, precision was calculated as the proportion of evaluated predictions that were correct. Performance was summarized by the area under the resulting precision–coverage curve, referred to as average precision.

At the amino acid level, performance was calculated from correctly assigned residues relative to the reference sequence. Each reference residue was matched to a predicted residue if the two residues shared a prefix or suffix mass within 0.5 Da. Casanovo amino acid-level scores were assigned to the matched reference residues. The prediction was deemed correct if the two residues were identical, and unmatched residues received a score of −1. A precision–coverage curve was then produced by ranking reference positions. A separate Ile/Leu-specific analysis considered only reference positions containing either of the two residues.

#### Direct Ile/Leu classification

To measure Ile/Leu discrimination independently of complete peptide reconstruction, we evaluated Casanovo_I/L_ using teacher forcing. For each reference peptide containing Ile or Leu, the model was supplied with the correct preceding amino acids in its C-terminal-to-N-terminal decoding direction. At each Ile/Leu position, we extracted the model scores assigned to the two possible residues. A discrimination score was calculated as

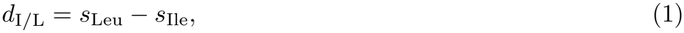

where *s*_Leu_ and *s*_Ile_ denote the raw (pre-softmax) decoder outputs for Leu and Ile, respectively. Larger values indicate a greater model preference for Leu. Each evaluated Ile/Leu position was assigned a binary reference label according to its known amino acid identity.

ROC curves were constructed by varying the threshold applied to the discrimination scores and calculating the corresponding true positive and false positive rates, with Leu treated as the positive class. Classification performance was summarized by the AUROC. This analysis was performed using both the sequence-similarity-aware and conventional peptide-level data partitions. The sequence-similarity-aware test set yielded 321,612 evaluated positions (104,183 Ile and 217,429 Leu) in 160,171 spectra, and the peptide-level test set yielded 383,037 positions (126,683 Ile and 256,354 Leu) in 163,475 spectra. Positions in spectra that had fewer than 20 peaks after Casanovo_I/L_’s preprocessing could not be scored by Casanovo_I/L_ and were excluded for both classifiers: 31 positions in 12 spectra for the sequence-similarity-aware test set and 64 positions in 19 spectra for the peptide-level test set. The sequence-only classifier was evaluated on the same positions.

#### Sequence-only Ile/Leu classification

To determine whether Ile/Leu identities could be predicted from peptide sequence context without spectral information, we trained an XGBoost classifier. For each Ile/Leu position in a PSM’s peptide, the corresponding residue was replaced by a mask token, while all other residues, including any additional Ile or Leu residues, were left unchanged. Thus, peptides containing multiple Ile/Leu residues contributed a separate example for each position, with only one residue masked at a time. Each masked sequence was represented by one categorical feature per position, aligned at the N-terminus and padded at the C-terminal end with a padding token to the length of the longest peptide in the data. Positions were tokens of the Casanovo vocabulary: a modified residue, such as oxidized methionine, was a single category distinct from the unmodified residue, and an N-terminal modification was a separate token at the first position. The classifier was trained to predict whether the masked residue was Ile or Leu. We used XGBoost version 3.3.0 with a binary cross-entropy objective and default hyperparameters except that the maximum number of boosting estimators was set to 10,000 and early stopping was applied after 100 rounds without improvement in AUROC on the validation set. For each partitioning strategy, the classifier was trained on the training set and early-stopped on the validation set of that partition, using the same peptide exclusion rule and the same exclusion of spectra with fewer than 20 peaks as in the evaluation.

Both classifiers were evaluated on the same set of Ile/Leu positions: each position in each test PSM was scored once by Casanovo_I/L_ and once by the sequence-only classifier. Because the data contain at most one PSM per precursor (modified peptide and charge), a peptide occurs in at most three PSMs (charge states 2–4).

#### Computational perturbation of spectral peak intensities

To identify spectral features influencing the model’s Ile/Leu predictions, we developed an iterative peak-intensity perturbation procedure. The analysis was restricted to spectra containing a single Ile or Leu residue for which Casanovo_I/L_ correctly predicted the complete reference peptide sequence. The original peptide prediction was designated the source sequence, and the otherwise identical peptide containing the alternative Ile/Leu residue was designated the target sequence.

Perturbations were applied to the spectrum as preprocessed by Casanovo_I/L_ for inference: square-root-transformed intensities of the 150 most intense peaks, after removal of the precursor peak (within 2 Da), restriction to *m/z* 50–2,500, and removal of peaks below 1% of the most intense square-root-transformed peak, scaled to unit L2 norm. Starting from this spectrum, we randomly selected one peak at each iteration and proposed an additive Gaussian perturbation to its intensity, with a standard deviation of 0.1. Perturbed intensities were constrained to be nonnegative, peak *m/z* values were left unchanged, and the spectrum was rescaled to unit L2 norm before each model evaluation. The modified spectrum was subsequently processed by Casanovo_I/L_ to obtain a new peptide prediction.

If the prediction remained identical to the source sequence, the perturbation was accepted and the modified spectrum was used for the next iteration. If the prediction matched the target sequence, the search was considered successful and terminated. Perturbations yielding any other peptide prediction were rejected. The procedure was repeated for a maximum of 1,000 proposed perturbations per spectrum. For successful searches, we applied a greedy pruning procedure to identify a reduced set of intensity changes sufficient to preserve the altered Ile/Leu prediction. Peaks whose intensities differed from the original spectrum were considered in random order. Each modified intensity was temporarily restored to its original value, and model inference was repeated. If the prediction remained identical to the target sequence, the modification was permanently removed; otherwise, the modified intensity was retained.

The remaining intensity changes were examined in relation to annotated fragment ions and their positions relative to the Ile/Leu residue. This analysis was applied to 200 spectra drawn at random from the 34,462 test spectra that Casanovo_I/L_ sequenced exactly, whose peptide contained exactly one Ile or Leu, and that were not excluded by the rule used for teacher-forced classification (8,315 with Ile and 26,147 with Leu). These spectra came from 200 distinct peptides (63 with Ile and 137 with Leu). The prediction was reversed in 153 of the 200 spectra (76.5%): in 61 of 63 spectra with Ile (97%) and 92 of 137 with Leu (67%); the remaining 47 searches reached 1,000 proposals without a successful search. Successful searches needed a median of 62 proposals before pruning, which was reduced to a median of four changed peaks (mean 7.5, maximum 60) after pruning; 59 needed only one or two. Each changed peak was matched to the closest theoretical fragment of the reference peptide within 0.05 *m/z*, considering b-, a-, b−H_2_O-, b−NH_3_-, y-, y −H_2_O-, and y−NH_3_-type ions, singly charged and, for precursors of charge 3 or more, doubly charged, with masses including any modifications. Of the 1152 changed peaks, 410 were annotated. Each annotated fragment was assigned to the backbone bond whose cleavage produces it.

#### Analysis of backbone fragment-ion intensity ratios

To investigate systematic differences in conventional backbone fragmentation between Ile- and Leu-containing peptides, we compared the intensities of b- and y-type ions produced by cleavage immediately before and after each Ile/Leu position.

For a peptide of length *n* containing Ile or Leu at position *k*, zero-indexed from the N terminus, the relevant fragment pairs were *b*_*k*_ and *b*_*k*+1_ for the b-ion series and *y*_*n−k−*1_ and *y*_*n−k*_ for the y-ion series. The corresponding log intensity ratios were defined as

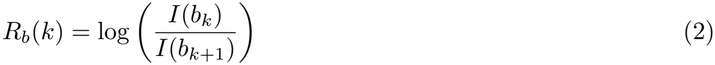

and

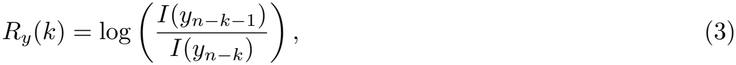

where *I* denotes the observed fragment-ion intensity.

The analysis was restricted to peptides without Ile or Leu at the first or either of the last two positions, as in the teacher-forced classification, and to spectra in which both fragment ions contributing to a ratio were observed. Ratios were calculated separately for Ile and Leu positions, and their empirical distributions were compared to identify systematic differences associated with residue identity.

The analysis used the sequence-similarity-aware test dataset comprising 278,346 spectra, of which 160,183 contained an evaluated Ile/Leu position (321,643 positions: 104,193 Ile and 217,450 Leu). The b-ion analysis included 36,779 Ile-associated and 74,321 Leu-associated intensity ratios, whereas the y-ion analysis included 54,439 Ile-associated and 115,582 Leu-associated ratios. Fragment ions were singly charged b- and y-type ions whose *m/z* values, including any modification masses, were calculated from the reference peptide. A fragment was considered observed if a peak lay within 0.05 *m/z* of it; if several peaks did, then the most intense was used. Ratios were computed from the raw peak intensities without normalization, because both intensities in a ratio come from the same spectrum.

#### Evaluation of diagnostic side-chain and low-mass fragments

To assess whether low-abundance diagnostic fragments could account for Ile/Leu discrimination, we systematically evaluated individual spectral intensities as residue classifiers. For each annotated spectrum containing an evaluated Ile/Leu position, peak intensities were extracted at predefined mass-to-charge values or offsets, and the resulting values were associated with the reference Ile/Leu label.

We first evaluated low-mass spectral features between 50 and 200 *m/z* using bins of width 0.1 *m/z*, yielding 1,500 candidate features. This analysis was intended to identify potential discriminatory information associated with low-mass fragments, including iminium-related products. Peak intensities were first divided by the most intense peak of the spectrum, and each bin took the largest such relative intensity of any peak within it, or zero if there was none. Each evaluated Ile/Leu position was a separate observation, labeled with its own residue, so a peptide containing both Ile and Leu contributed observations of both classes. Positions were selected with the same exclusion rule as for the teacher-forced classification: 321,643 positions (104,193 Ile and 217,450 Leu) in 160,183 spectra. The low-mass features depend only on the spectrum and were therefore shared by all evaluated positions of a spectrum.

We additionally investigated potential side-chain cleavage products by evaluating mass-to-charge offsets relative to the b- and y-type ions containing the target Ile/Leu residue. For the b-ion series, the reference fragment was the ion terminating at the target residue; for the y-ion series, the reference fragment was the ion beginning at that residue. Offsets spanning −100 to +100 *m/z* were evaluated in increments of 0.1 *m/z*, yielding 2,000 candidate offsets for each ion series.

For each candidate *m/z* feature, spectral intensities were ranked and used to construct an ROC curve for distinguishing Ile from Leu. Discrimination was summarized by AUROC, with values near 0.5 indicating an absence of useful discrimination by the individual feature. Features were evaluated across the sequence-similarity-aware test dataset, yielding 5,500 AUROC measurements across the low-mass and fragment-relative analyses. The feature vectors were sparse, with on average 25.8 of the 1,500 low-mass bins of a spectrum containing a peak, and 24.0 and 17.3 of the 2,000 bins around the b- and y-type reference ions of a position containing a peak (medians 22, 13, and 7). Most individual bins were non-zero for fewer than 0.3% of observations (medians 0.25%, 0.28%, and 0.21%), but the most frequently occupied bins were non-zero for 67%, 27%, and 30% of observations, respectively.

### Antibody sequencing validation

#### *De novo* peptide prediction and reference mapping

The antibody validation dataset comprised conventional HCD spectra acquired from the four independently characterized monoclonal antibodies described above. Casanovo_I/L_ was applied to these spectra and PSMs with a confidence score of at least 0.5 were retained. Of the 77,179 predictions generated across the antibody dataset, 17,329 met this threshold. Predicted peptide sequences were subsequently mapped to the corresponding reference antibody sequences, allowing substitutions between Ile and Leu but otherwise requiring agreement with the reference sequence. Of the retained PSMs, the predicted peptides mapped to 127 peptide locations (a reference peptide at a given position in a given chain) in the heavy- and light-chain variable regions. Because the four antibodies were pooled, a PSM cannot be attributed to a single antibody, so a peptide from a framework region shared by two antibodies mapped to a location in each and was counted for each. For each peptide location, the highest-scoring PSM mapped to it was selected for evaluation. Peptides without Ile or Leu, as well as peptides that could not be mapped unambiguously because alternative Ile/Leu-containing sequences occurred in the reference, were excluded from the Ile/Leu-specific analysis. After these exclusions, 105 peptide locations containing Ile or Leu were evaluated, corresponding to 95 distinct peptide sequences, 10 of which occur in two antibodies.

A peptide was considered correctly assigned with respect to Ile/Leu identity when all evaluated Ile/Leu positions in its selected prediction matched the reference sequence. Peptide-level Ile/Leu accuracy was defined as the proportion of evaluated Ile/Leu-containing peptides for which these assignments were correct.

#### Consensus Ile/Leu assignment and sequence coverage

To combine evidence from overlapping peptide predictions, we constructed a position-level consensus across the antibody heavy- and light-chain variable regions. Each retained PSM whose sequence mapped to a variable region contributed, at every Ile/Leu position it covered, its *de novo* Leu score, *P* (Leu)*/*(*P* (Leu) + *P* (Ile)), taken from the model’s output at that residue. For each reference Ile/Leu position covered by one or more retained PSMs, the consensus was Leu if the score furthest from 0.5 was greater than 0.5, and Ile otherwise.

Position-level accuracy was calculated as the number of correctly assigned Ile/Leu positions divided by the total number of covered Ile/Leu positions. Coverage was defined as the fraction of all reference Ile/Leu positions within the antibody variable regions for which at least one eligible peptide prediction was available. Positions without an eligible prediction were classified as uncovered rather than incorrect. This resulted in 112 Ile/Leu positions across the heavy- and light-chain variable regions of the four antibodies. Accuracy and coverage were evaluated using the confidence threshold of 0.5 and compared with the corresponding assignments obtained without confidence filtering.

#### Teacher-forced classification of antibody spectra

To evaluate Ile/Leu discrimination independently of full peptide reconstruction, we additionally performed teacher-forced classification on the antibody spectra by providing the correct preceding amino acids to the model and extracting the scores assigned to Ile and Leu at each evaluated position. Because the antibody spectra have no independent peptide identifications, the correct peptide for each spectrum was derived from its Casanovo_I/L_ prediction: predictions whose sequence, with Ile and Leu treated as equivalent, mapped to the antibody reference sequences, and whose mappings all agreed on Ile/Leu identity, were assigned the reference Ile/Leu residues. All PSMs were used, regardless of Casanovo score, except those with Ile/Leu in the first or the last two residues, as well as PSMs whose Ile/Leu-masked sequence occurred in the reference with both Ile and Leu variants. This gave 2,300 Ile/Leu residue observations (1,855 Leu, 445 Ile) at 74 of the 112 variable-region Ile/Leu positions. Classification was restricted to Ile/Leu positions within the heavy- and light-chain variable regions. Discrimination scores and AUROC were calculated as described for the MassIVE-KB evaluation.

## Data availability

The MassIVE-KB datasets used for model training and evaluation are publicly available through the MassIVE-KB spectral library repository (https://massive.ucsd.edu/ProteoSAFe/static/massive-kb-libraries.jsp). The sequence-similarity-aware and conventional peptide-level training, validation, and test partitions are available on Zenodo at https://doi.org/10.5281/zenodo.25324376 as annotated MGF files. The antibody mass spectrometry data and corresponding Casanovo results have been deposited to the ProteomeXchange Consortium ^20^ via the PRIDE repository under accession PXD086556.

## Code availability

Casanovo is open-source software distributed under the Apache 2.0 license and is available at https://github.com/Noble-Lab/casanovo. Ile/Leu-aware peptide sequencing is supported by Casanovo v5.3.0 and is enabled by default. Data and scripts to reproduce all manuscript figures are available on Zenodo at https://doi.org/10.5281/zenodo.24991772 and GitHub at https://github.com/bittremieux/casanovo-il-figures, respectively.

## Acknowledgements

This work was funded by National Science Foundation award 2245300, by the National Institute of Allergy and Infectious Diseases (NIAID), National Institutes of Health (NIH), Department of Health and Human Services Contract No. 75N93019C00040 and 75N93024C00069, as well as award S10OD030237 from NIGMS. W.B. acknowledges support by the Research Foundation – Flanders (FWO G087625N).

## Author contributions

|  | WB | GS | JS | BJH | RL | LC | DJV | NJM | MG | WSN |
|---|---|---|---|---|---|---|---|---|---|---|
| Conceptualization | • | • | • |  |  |  |  |  | • | • |
| Data curation |  | • |  | • |  |  |  |  |  |  |
| Funding acquisition |  |  |  |  |  | • | • | • | • | • |
| Investigation |  | • |  | • | • |  |  |  |  | • |
| Methodology | • | • | • |  |  |  |  |  | • | • |
| Software | • | • | • |  |  |  |  |  |  |  |
| Resources |  |  |  |  |  | • | • | • |  |  |
| Supervision |  |  |  |  |  |  |  |  | • | • |
| Validation |  | • | • |  |  |  |  |  |  | • |
| Visualization | • | • |  |  |  |  |  |  |  | • |
| Writing—original draft |  | • |  |  |  |  |  |  | • | • |
| Writing—review & editing | • | • | • | • | • |  |  |  | • | • |

