## Supplementary figures for "Deep learning-based *de novo* peptide sequencing enables discrimination of isoleucine and leucine from conventional tandem mass spectra"

### Supplementary information

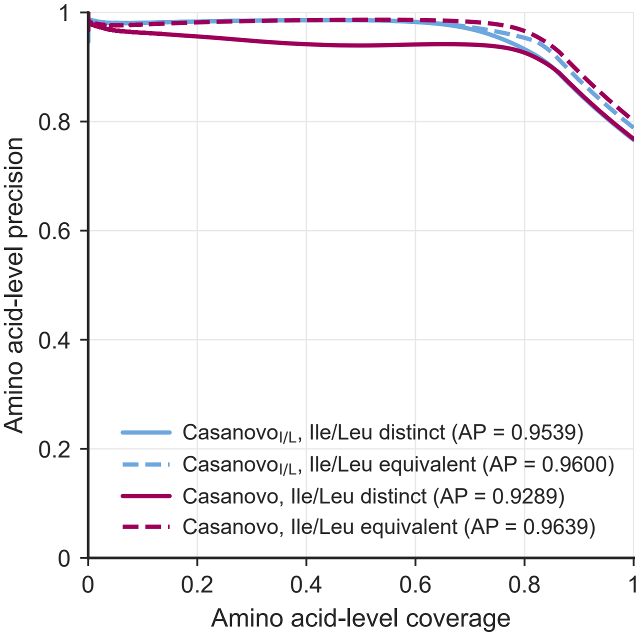


Supplementary Figure 1: **Overall amino acid-level *de novo* sequencing performance.** Precision–coverage curves comparing conventional Casanovo and Casanovo$_{I/L}$ across all amino acid positions in the held-out test set. Performance is evaluated with Ile and Leu treated either as equivalent or as distinct residues.

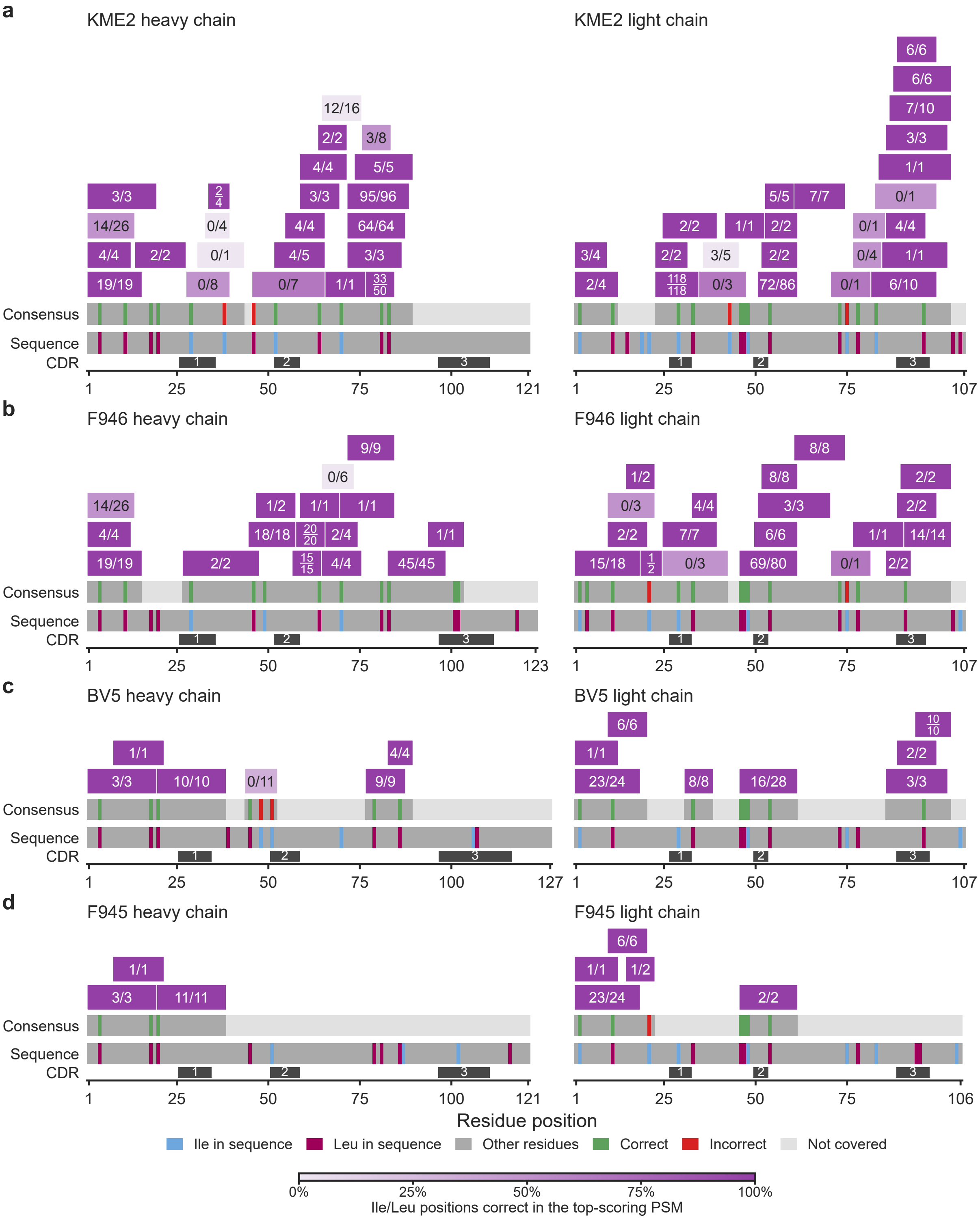


Supplementary Figure 2: **Pileup visualization of all $\text{Casanovo}_{\text{I/L}}$ antibody sequencing results.** Panels **(a–d)** show KME2, F946, BV5, and F945, respectively, with the heavy chain on the left and the light chain on the right. $\text{Casanovo}_{\text{I/L}}$ predictions are mapped to ground truth antibody sequences, allowing mismatches of Ile/Leu. Numbers on each peptide indicate the total number of correct PSMs and the total number of PSMs for that peptide. Each distinct peptide is colored according to the proportion of Ile/Leu positions that are predicted correctly by the top-scoring PSM associated with that peptide. The plot excludes peptides with no Ile/Leu positions as well as peptides that cannot be resolved because both variants (e.g., KLELKRT and KLEIKRT) appear in the ground truth. The Consensus and Sequence tracks show the $\text{Casanovo}_{\text{I/L}}$ consensus predictions and the positions of Ile/Leu residues in the ground truth, respectively. The numbered CDR track marks complementarity-determining regions 1–3.
